# Mean versus variance: The effects of habitat quality and prey sensitivity on multitrophic metacommunities

**DOI:** 10.64898/2026.12.11.773268

**Authors:** Tobias Elsässer, Shawn J. Leroux, Ralf B. Schäfer, Jürg W. Spaak

## Abstract

Habitat quality and differences among species in their responses to environmental conditions can shape ecological communities across landscapes, but the relative importance of their respective means and variances remains poorly understood. We used a spatially explicit aquatic–terrestrial predator–prey metacommunity model to investigate how the mean and variance of habitat quality and prey sensitivity influence community structure under different dispersal intensities. We quantified total abundance and alpha, beta, and gamma diversity separately for prey and predator communities.

Mean habitat quality and mean prey sensitivity generally had stronger effects on abundance, alpha diversity, and gamma diversity than their corresponding variances. Increasing mean prey sensitivity reduced prey abundance and diversity but increased several predator community metrics, reflecting an assumed positive relationship between prey sensitivity and the energetic value of prey to predators. In contrast, habitat quality variance had its strongest effects on beta diversity, particularly at low predator dispersal, while effects on our other diversity metrics remained weak. Increasing predator dispersal strongly weakened the positive effect of habitat quality variance on beta diversity at both trophic levels, even though prey did not disperse between habitats.

Our findings demonstrate that the mean and the variance of habitat quality and prey sensitivity influence different dimensions of community structure and that dispersal moderates these relationships across trophic levels.

## Introduction

Human activities are rapidly altering environmental conditions across landscapes, contributing to widespread changes in biodiversity and community composition (Foley et al., 2005; Vitousek et al., 1997). Habitat degradation associated with agriculture, urbanization, pollution, and other forms of land use change can reduce the abundance and persistence of sensitive species, ultimately reshaping ecological communities. In freshwater ecosystems, for example, agricultural inputs such as pesticides can strongly alter community composition and lead to the loss of sensitive aquatic insects (Beketov et al., 2013; Stehle & Schulz, 2015).

Importantly, environmental conditions are rarely spatially uniform. Habitats within the same landscape can differ substantially in their environmental conditions, thereby creating spatial environmental heterogeneity. Because species differ in their habitat requirements, including their tolerance to stressors, such heterogeneity can promote differences in community composition among habitats and thereby contribute to biodiversity at larger spatial scales (Leibold et al., 2004; Rolls et al., 2023).

Such differences in species sensitivity have been observed in experimental streams, where twelve common invertebrate taxa showed variable responses to an insecticide, ranging from significant declines in abundance to no significant response (Schulz et al., 2002). Differences in sensitivity to the same stressor can lead to contrasting changes in species abundances and consequently reshape community composition. Variation among species in their responses to environmental conditions, commonly referred to as response diversity, has received considerable attention as a mechanism supporting functional compensation and ecosystem resilience (Mori et al., 2013). However, response diversity depends on the environmental variables considered (Polazzo et al., 2024). In addition to variation in species responses, the mean response of species to environmental change can be an important determinant of community composition (De Laender et al., 2023). Understanding biodiversity patterns across landscapes therefore requires consideration of both average habitat conditions and their spatial variation.

Beyond environmental conditions and species-specific responses, community structure is shaped by numerous ecological and evolutionary processes, including biotic interactions, stochastic processes, adaptation, and dispersal (Chase et al., 2020; Thompson & Fronhofer, 2019). Dispersal is particularly relevant in spatially structured systems, as it connects local communities across landscapes. Metacommunity theory provides a framework for understanding how local environmental conditions and regional movement processes jointly shape community structure (Leibold et al., 2004). When dispersal is limited, environmental differences can generate distinct local communities, whereas increasing dispersal may homogenize communities and weaken these differences (Mouquet & Loreau, 2003). Recent studies of freshwater metacommunities have highlighted the importance of environmental conditions and spatial factors such as habitat connectivity and dispersal limitation in shaping biodiversity, although their relative contributions vary across ecological and geographical contexts (da Silva et al., 2026; Escobar-Camacho et al., 2025). Consequently, biodiversity patterns across landscapes can emerge from the interplay between environmental heterogeneity, species-specific sensitivities, and dispersal among habitats.

In multitrophic communities, these relationships are further shaped by trophic interactions, as environmental changes affecting one trophic level can influence others through changes in resource availability, prey composition, or predation pressure (Guzman et al., 2019). Aquatic–terrestrial ecosystems are prime examples of such connections, as insects emerging from streams provide food for riparian predators. In an experiment with artificial streams, a 60% reduction in streamflow resulted in a 2.9-fold decline in emerging mayflies, stoneflies, and caddisflies, accompanied by a 2.6-fold decline in riparian web-building spiders of the genus *Tetragnatha* (Ogbeide et al., 2025). Although changes in riparian habitat conditions may also have contributed to the spider response, this illustrates how environmental changes can propagate across trophic levels. Such responses can depend on prey abundance, composition, and nutritional quality (Marczak & Richardson, 2007; Ohler et al., 2023; Petchey, 2000; Twining et al., 2019), while consumer dispersal can further modify trophic interactions across habitats (Limberger & Wickham, 2011). Consequently, understanding the effects of environmental heterogeneity and dispersal on biodiversity requires considering trophic relationships.

Several previous studies have shown that environmental heterogeneity, dispersal, species traits, and trophic interactions jointly shape ecological communities across landscapes. For example, environmental heterogeneity and variation in species traits can jointly influence community structure and biodiversity–productivity relationships (Hodapp et al., 2016). Furthermore, the effects of environmental heterogeneity on local and regional diversity can depend on dispersal intensity (Mohammed et al., 2022). These findings also apply to multitrophic metacommunities. For instance, dispersal can generate spatial patterns in species abundances that promote local diversity (Guill et al., 2021), and spatial resource heterogeneity can influence the stability of predator–prey dynamics (Woodie & Anderson, 2025). Habitat quality and predator dispersal affected the abundances of four interacting species differently, including through indirect trophic interactions (Elsässer et al., 2026). Recent modelling studies have further demonstrated that the effects of environmental heterogeneity depend on dispersal and species adaptation (Moisset de Espanés et al., 2026), that the spatial arrangement of habitats influences metacommunity structure (Ai & Farnon Ellwood, 2022), and that dispersal kernels can modify the contributions of different ecological processes to species fitness and metacommunity diversity (Wisnoski et al., 2026).

Alongside these spatial processes, recent research has highlighted the importance of distinguishing between mean species responses and variation among species. For example, mean species responses have been identified as important predictors of community stability following disturbances (Kunze et al., 2026), while both mean responses and response diversity can determine how multiple environmental stressors affect species coexistence (Laloux & De Laender, 2026). Moreover, Jarillo et al. (2026) identified mean taxon tolerance and differences in tolerance between trophic levels as important predictors of food-web resistance to environmental change. Together, these studies highlight the importance of spatial environmental variability, the mean and variation of species responses, and the ecological processes connecting species and habitats. However, it remains less clear how the relative importance of mean and variance in both habitat quality and prey sensitivity differs among components of biodiversity and trophic levels, and how predator dispersal modifies these relationships. To address this gap, we examined how differences in the mean and variance of habitat quality and prey sensitivity were related to total abundance and alpha, beta, and gamma diversity of prey and predator communities across different predator dispersal scenarios. Specifically, we asked three questions:

1. How do mean habitat quality and differences in habitat quality affect prey and predator communities?
2. How do mean prey sensitivity to habitat quality and differences in this sensitivity affect these communities?
3. How does predator dispersal change the effects of habitat quality and prey sensitivity on prey and predator communities?

To answer these questions, we extended our previous spatially explicit aquatic-terrestrial metacommunity model (Elsässer et al., 2026) to include ten prey and five predator species. We simulated predator-prey communities across 1,000 heterogeneous landscapes, varying habitat quality among habitats and environmental sensitivity among prey species. By examining these communities across 20 different predator dispersal scenarios, we investigated how environmental conditions, species sensitivities, and dispersal jointly shape abundance and biodiversity at both trophic levels (Fig. 1).

**Figure 1.**
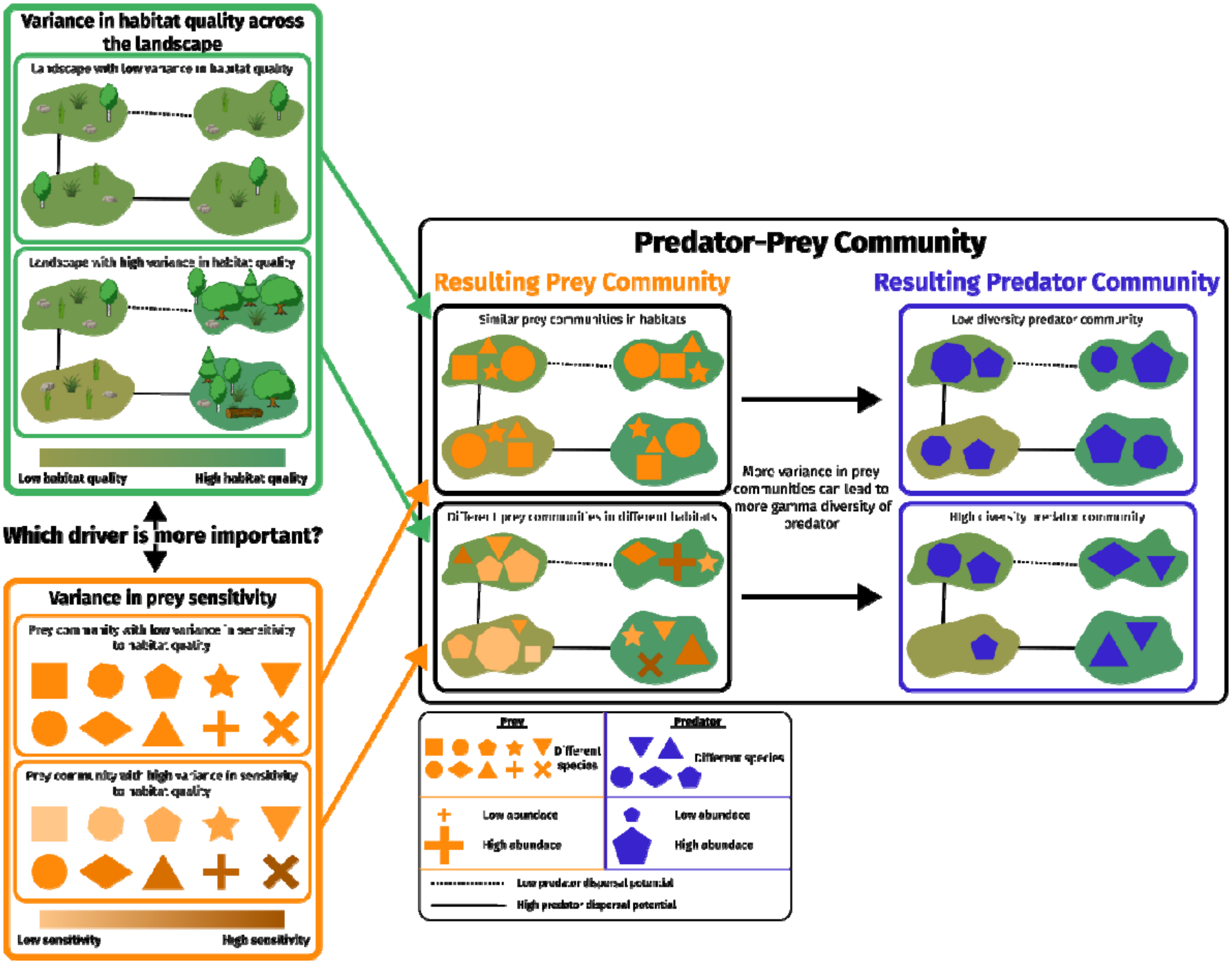
Conceptual overview on research approach targeting the importance of mean and variance in habitat quality and prey sensitivity. Habitat quality variance (green) represents differences in habitat quality among habitats within a landscape, whereas prey sensitivity variance (orange) represents differences among prey species in their responses to habitat quality. We hypothesized that greater variation in either factor would increase differences in prey community composition and abundance among habitats, potentially increasing prey beta and gamma diversity. These differences in prey communities may subsequently support greater regional predator diversity through trophic interactions. Shapes represent species, symbol sizes indicate relative abundance, and colours represent gradients in habitat quality (green) or prey sensitivity (orange). Dotted and solid lines between habitat patches indicate low and high predator dispersal potential between habitats, respectively. All relationships represent the conceptual approach and hypothesis and not simulation results.

## Material and Methods

### 2.1 General

To investigate how environmental heterogeneity of habitats and response diversity jointly shape predator and prey communities, we extended the spatially explicit metacommunity model of Elsässer et al. (2026) to incorporate more species and variation in prey sensitivity to aquatic habitat quality. The original model represented interactions between two prey species (one aquatic-origin and one terrestrial-origin) and two predator species in their terrestrial life stage to investigate the effects of habitat quality and dispersal. We found that the relative importance of habitat quality and predator dispersal differed among species, with both factors also indirectly affecting species abundances through trophic interactions. In the present model, we included ten prey species in their terrestrial phase covering a gradient in sensitivity to aquatic habitat quality, ranging from terrestrial-origin prey (e.g., houseflies) to aquatic-origin prey (e.g., midges). Prey of aquatic origin were considered more sensitive. Rather than explicitly modelling insect emergence, we represented the effects of aquatic habitat degradation on terrestrial prey availability through reductions in habitat quality and consequently in prey carrying capacity, with stronger reductions in carrying capacity for more sensitive species. Terrestrial habitat quality did not directly affect local population dynamics. Emerging aquatic insects can provide greater nutritional benefits to predators due to their often high content of long-chain polyunsaturated fatty acids (PUFAs) (Ohler et al., 2023; Parmar et al., 2022). We therefore assumed that more sensitive prey provided greater energetic benefits to predators (Section 2.4). We included five mobile predatory insect species, such as dragonflies and damselflies, that dispersed among stream-associated habitats depending on landscape connectivity, whereas prey populations were restricted to their local habitat. Habitat quality was calculated from upstream agricultural land use.

Using this modelling framework, we quantified how the mean and variance of habitat quality across habitats and prey sensitivity to habitat quality across species shaped predator and prey community structure. To determine how these effects depended on predator dispersal intensity, we repeated simulations across a range of predator dispersal rates and community parameterizations (Fig. 2).

**Figure 2:**
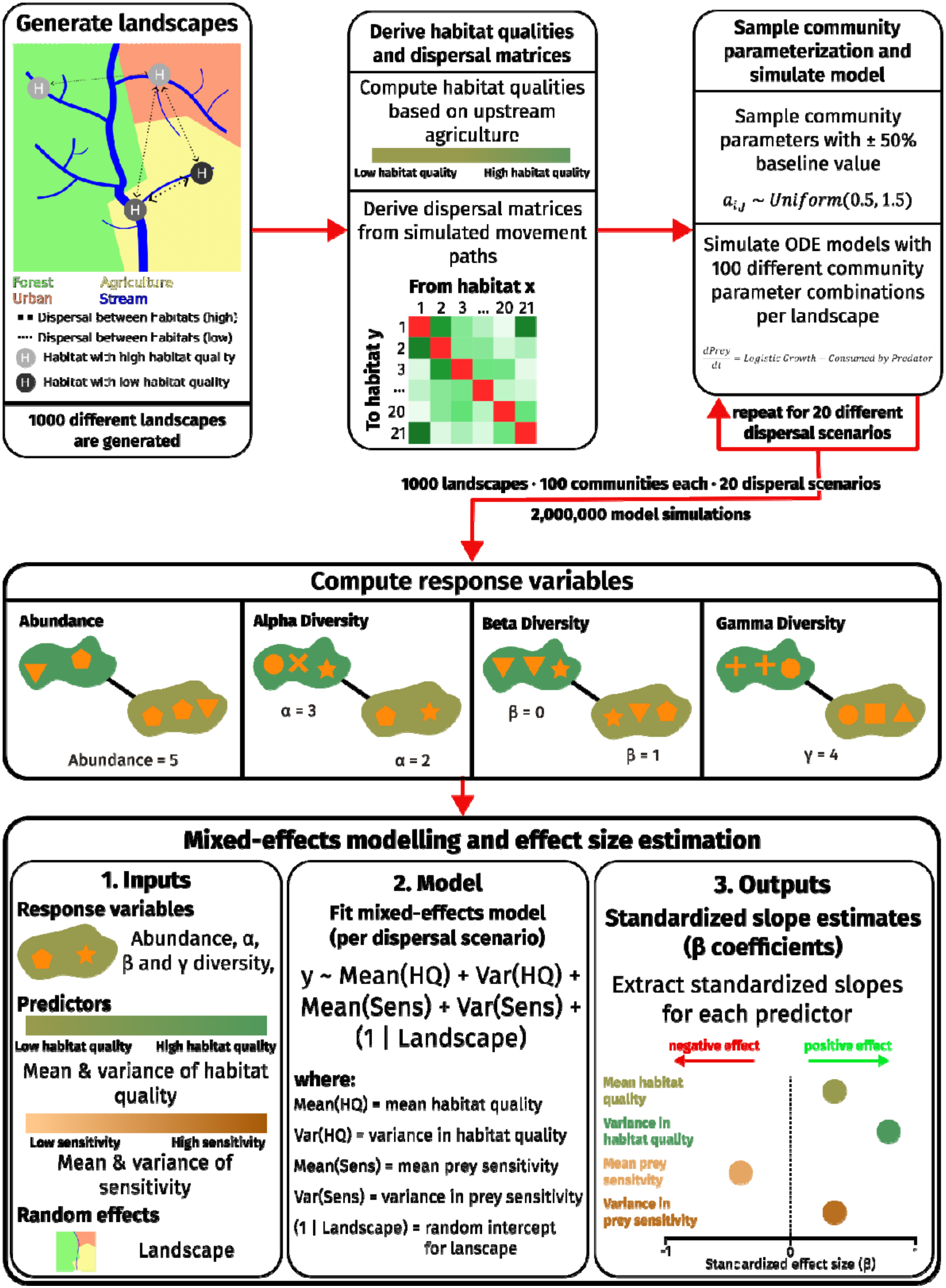
Workflow of modelling and statistical analysis. First, we generated 1,000 heterogeneous landscapes, each containing 21 stream-associated habitats. For each landscape, habitat quality was calculated from upstream agricultural land use, and dispersal matrices were derived from simulated movement between habitats. Second, we sampled community parameters and simulated the predator-prey dynamics using an ordinary differential equation (ODE) model for 100 community parameterizations per landscape. The complete simulation was repeated across 20 predator-dispersal scenarios, resulting in 2,000,000 model simulations. From each simulation, we calculated total abundance and alpha-, beta-, and gamma-diversity as community response variables. Finally, for each dispersal scenario, mixed-effects models related these response variables to the mean and variance of habitat quality and prey sensitivity, with landscape identity included as a random intercept. We then extracted standardized regression coefficients (β) to compare the direction and magnitude of predictor effects.

### 2.2 Landscape generation

To generate spatial variation in habitat quality and landscape connectivity, we created 1,000 simulated landscapes following Elsässer et al. (2026). Each landscape contained 21 stream-associated habitats embedded within a heterogeneous land-use matrix. From these landscapes, we derived two inputs for the community model: habitat quality for each habitat and species-specific dispersal matrices describing predator dispersal among habitats.

We assumed habitat quality (*q*_*x*_) in habitat *x* decreased linearly with the proportion of agricultural land in the watershed upstream of habitat *x* and calculated it as follows:

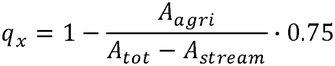

where *A*_agri_,*A*_stream_, and *A*_tot_ denote the agricultural, stream, and total landscape area, respectively.

We represented landscape connectivity using species-specific dispersal matrices (*D*_*xy*_ ), in which off-diagonal elements describe dispersal rates from habitat *y* to habitat *x*. The matrices were not necessarily symmetric, as dispersal strengths could differ between directions. Matrix entries represented normalized relative dispersal strengths, with diagonal elements representing emigration from the focal habitat. For each landscape, we generated a set of 100 dispersal matrices based on simulated movement paths (for details see Elsässer et al., 2026). These matrices reflected variation in predator dispersal ability. The usage and assignment of dispersal matrices are described in Section 2.4. We assumed that only predators moved between habitats, reflecting their potentially greater dispersal capacity compared with smaller prey insects (Bilton et al., 2001; Costa et al., 2013; Jenkins et al., 2007; Wilkinson et al., 2025).

### 2.3 Simulation of community dynamics

The regional species pool comprised ten prey and five predator species distributed across 21 habitats. Let *R*_*i,x*_ denote the abundance of prey species *i* in habitat *x* and *P*_*j,x*_ the abundance of predator species *j* in habitat *x*. All predator species could consume all prey species, with species-pair-specific attack rates and handling times, while ecological efficiency depended on both predator identity and prey sensitivity (Section 2.4). Prey populations were restricted to their habitat, whereas predators dispersed according to landscape-specific connectivity matrices.

#### Prey dynamics

Prey populations grew logistically, while predation reduced their abundance. We modelled their dynamics as follows:

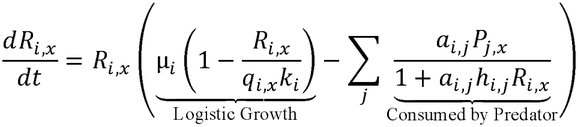

where *μ*_*i*_ is the intrinsic growth rate of prey species *i, k*_*i*_ is its baseline carrying capacity, and *q*_*i,x*_ is the effective habitat quality experienced by prey species *i* in habitat *x*. Thus, the habitat-specific carrying capacity was given by *q*_*i,x*_*k*_*i*_, following the general approach of linking local prey carrying capacity to environmental conditions in spatial predator-prey models (e.g. Hauzy et al., 2013). Effective habitat quality depended on both landscape-derived habitat quality and the sensitivity of the respective prey species, as described in Section 2.4.

Predation followed a Holling type-II functional response. The parameters *a*_*i,j*_ and *h*_*i,j*_ represent the attack rate and handling time of predator *j* feeding on prey *i*, respectively.

#### Predator dynamics

Predator populations increased through consumption of prey, declined through mortality, and dispersed among habitats. Their dynamics were described by

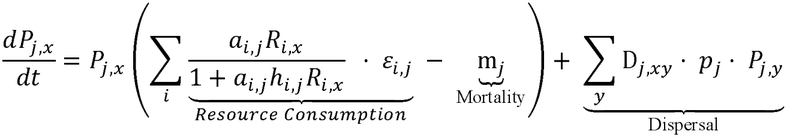

where *ε*_*i,j*_ is the ecological efficiency with which predator (j) converts consumed prey (i) into predator growth, m_*j*_ is the mortality rate of predator *j*, and D_*j,xy*_ is its dispersal matrix. The term D_*j,xy*_ · *p*_*j*_ · *P*_*j,y*_ represents the net change in the abundance of predator *j* in habitat *x* resulting from emigration and immigration from habitats *y*. The exact parameter relationships, parameter distributions, and imposed predator trade-off between ecological efficiency and mortality are described in Section 2.4.

### 2.4 Model Parameters

We generally followed baseline parameter values from Elsässer et al. (2026), i.e. the parameters follow mean insect parameters from the FoRAGE database (Uiterwaal et al., 2022) with a random noise factor, except for the intrinsic prey growth rate *μ*_*i*_, which was increased to accommodate the larger prey species pool of the present model. The selected value resulted in simulated local predator abundances that generally remained below 100 individuals per habitat, broadly consistent with abundances reported for *Coenagrion mercuriale* by Hepenstrick et al. (2012).

To account for variation in species traits and community composition, we generated 100 independent community parameterizations for each landscape. We independently sampled prey growth rates μ_*i*_, prey carrying capacities *k*_*i*_, handling times *h*_*i,j*_, and predator dispersal proportion *p*_*j*_ from uniform distributions ranging from 50% to 150% of their baseline values. We sampled attack rates *a*_*i,j*_ between zero and 150% of their baseline value. We varied predator ecological efficiency and mortality jointly, as described below. All baseline values and sampling distributions are provided in Appendix Table S1.

#### Prey sensitivity and effective habitat quality

Prey species differed in their sensitivity to habitat quality. For each community parameterization, we independently sampled a sensitivity value *s*_*i*_ for each prey species *i* according to

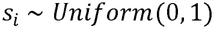

We calculated the effective habitat quality experienced by prey species *i* in habitat *x* as follows:

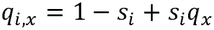

where *q*_x_ is the landscape derived habitat quality of habitat *x*. This formulation allowed prey species to insensitive to differ continuously in their response to environmental conditions. A prey species with *s*_*i*_ = 0 was insensitive to habitat quality and experienced an effective habitat quality of *q*_*i,x*_ = 1 in every habitat. In contrast, a fully sensitive species with *s*_*i*_ = 1 experienced the landscape-derived habitat quality directly, such that *q*_*i,x*_ = *q*_*x*_. Effective habitat quality modified the carrying capacity of prey species *i* in habitat *x*, which was given by *q*_*i,x*_ *k*_*i*_. A schematic representation of this relationship is shown in Appendix Fig. S2.

#### Predator-prey interactions

We modelled predator-prey interactions using species-pair-specific attack rates *a*_*i,j*_, handling times *h*_*i,j*_, and ecological efficiencies *ε*_*i,j*_ .

We assumed a positive linear relationship between prey sensitivity to aquatic habitat quality and ecological efficiency. This assumption was motivated by the nutritional differences between aquatic-origin and terrestrial-origin insects. In particular, emerging aquatic insects often contain higher concentrations of physiologically important long-chain PUFAs, such as eicosapentaenoic acid (EPA), than terrestrial insects (Parmar et al., 2022). These compounds are important components of cell membranes and can contribute to consumer growth, body condition, and immune function (Ohler et al., 2023; Twining et al., 2016). Consequently, the nutritional benefits obtained by predators may depend on prey identity rather than prey abundance alone. We represented these differences by assuming that consumption of more sensitive prey resulted in a greater contribution to predator population growth per prey individual consumed. We calculated the ecological efficiency with which predator *j* converted consumed prey *i* into predator population growth as follows:

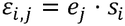

where *e*_*j*_ is the baseline ecological efficiency of predator *j* and *s*_*i*_ is the habitat-quality sensitivity of prey species *i*. Consequently, prey sensitivity did not directly alter the rate at which prey were consumed but modified the contribution of consumed prey to predator population growth.

#### Covariation between predator efficiency and mortality

To represent differences in predator life-history strategies, we imposed a positive relationship between baseline ecological efficiency and mortality through a predator-specific scaling factor. For each predator species *j*, we sampled the scaling factor as follows:

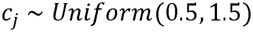

We then calculated predator mortality and baseline ecological efficiency as

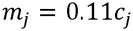

and

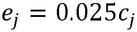

respectively. We applied the same scaling factor to both parameters, such that predators with greater ecological efficiency also experienced higher mortality. We intended this relationship to represent a simple fast-slow life-history axis, in which higher rates of resource conversion were associated with greater mortality, while maintaining a constant ratio between baseline ecological efficiency and mortality (Réale et al., 2010; Ricklefs & Wikelski, 2002).

#### Assignment of dispersal matrices

For each landscape, we generated 100 dispersal matrices from independent movement simulations, as described in Section 2.2. For each community simulation, we randomly sampled five matrices from the corresponding landscape-specific pool and assigned them to the five predator species. Predators within the same community could therefore differ in their dispersal abilities, while all assigned matrices reflected the spatial structure of the same landscape. The manipulation of dispersal intensity among experimental scenarios is described in Section 2.5.

### 2.5 Simulation design and numerical implementation

#### Simulation design

For each of the 1,000 landscapes, we simulated 100 independently parameterized predator-prey communities. Each community contained ten prey and five predator species distributed across the 21 habitats. Community parameter values were sampled as described in Section 2.4, and we assigned each predator species a dispersal matrix from the landscape-specific pool of 100 matrices.

To determine how predator dispersal modified the effects of habitat-quality heterogeneity and prey-sensitivity heterogeneity, we repeated the complete simulation experiment across 20 dispersal scenarios. These scenarios ranged from no dispersal to 200% of the reference dispersal level (Appendix Table S2), with 100% corresponding to the dispersal intensity used in Elsässer et al. (2026).

For each dispersal scenario, we scaled the assigned dispersal matrix of predator species *j* by its predator-specific dispersal proportion *p*_*j*_. We sampled *p*_*j*_ from a uniform distribution ranging from 50% to 150% of the scenario-specific reference value. Thus, predator species differed in dispersal intensity within a community, while the overall level of dispersal was controlled by the respective simulation scenario. At a dispersal level of 0%, all dispersal terms were set to zero, whereas a level of 200% doubled the reference dispersal intensity.

#### Numerical implementation

We initialized all predator populations at an abundance of 50 individuals per habitat and all prey populations at 300 individuals per habitat. We simulated community dynamics from t = 0 to t = 10,000 days. Because some simulated communities retained persistent temporal fluctuations during the late simulation period, analyses did not assume that all communities reached a strict equilibrium. Instead, community properties were characterized from abundances during the final simulation period, as described below. We solved the system of ordinary differential equations using the *lsoda* integration algorithm implemented in the R package deSolve (Soetaert et al., 2010) .

### 2.6 Community abundance and diversity metrics

To reduce sensitivity of community metrics to the phase of persistent predator-prey oscillations, we characterized abundances using mean species abundances over the final 2,000 simulated days (t = 8000-10,000) rather than abundances at a single endpoint. For each species and habitat, we averaged abundance across this period, and these mean abundances were subsequently used to calculate community metrics. A species was considered present in a habitat when its mean abundance exceeded two individuals, thereby excluding very small numerical abundances from being treated as established populations.

We calculated total abundance as the sum of mean abundances across all species and habitats. Alpha diversity represented the average number of species present per habitat across the 21 habitats of a landscape, while beta diversity measured the mean pairwise Jaccard dissimilarity in species composition among habitats. Gamma diversity represented the total number of species present in at least one habitat within the landscape. We calculated all metrics separately for predators and prey for each community parameterization and dispersal scenario.

### 2.7 Temporal dynamics

Inspection of simulation trajectories revealed that some communities approached approximately constant late-stage abundances, whereas others retained substantial temporal variability in the form of persistent predator-prey oscillations (Fig. 3). To quantify this variability, we treated abundances below two individuals within a habitat as zero for each prey and predator species and then summed species abundances across all 21 habitats at each recorded time point. Species that were absent throughout the complete analysis period were excluded. We quantified temporal variability of each remaining species using the coefficient of variation (*CV*),

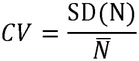

Where N represents its total abundance across habitats. We then calculated a system-level temporal *CV* as the mean *CV* across all prey and predator species.

**Figure 3.**
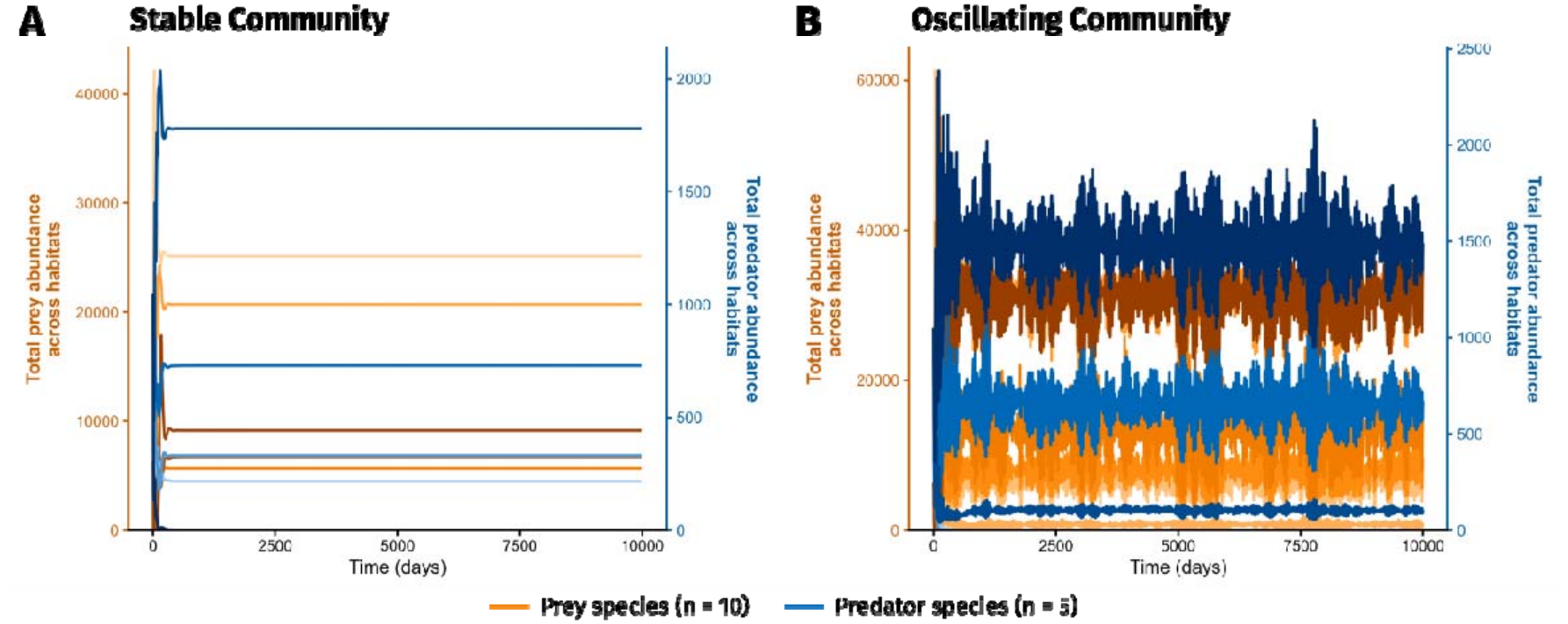
Temporal dynamics of simulated predator-prey metacommunities. Total abundances of individual prey (orange) and predator (blue) species, summed across all 21 habitats, are shown over the simulation period for two representative communities. (A) A community approaching approximately constant late-stage species abundances and (B) a community retaining persistent predator-prey oscillations. Note the different y-axes for prey (left) and predators (right). For all further analysis we used the mean abundance over the final 2000 days.

We classified simulations with a system-level temporal *CV*>10^-3^ as temporally variable. We selected this threshold based on inspection of the log-scale distribution of temporal *CV* values (Appendix Fig. S1).

### 2.8 Statistical analysis

We used linear mixed-effects models to quantify relationships between landscape characteristics and community structure and to evaluate associations between predator and prey community metrics. We conducted analyses separately for each of the 20 predator dispersal scenarios. Because 100 independently parameterized communities were simulated for each landscape, landscape identity was included as a random intercept to account for the non-independence of simulations originating from the same landscape.

First, we quantified the effects of variation in habitat quality and variation in prey sensitivity to habitat quality on predator and prey communities. We fitted separate models for total abundance, mean alpha diversity, mean beta diversity, and gamma diversity of predators and prey. In each model, variance in habitat quality, mean habitat quality, variance in prey sensitivity, and mean prey sensitivity were included simultaneously as fixed effects. Including all four predictors in the same model allowed their partial effects to be compared while accounting for variation in the remaining predictors. We assessed multicollinearity among the four predictors using variance inflation factors (VIFs) and found no evidence of substantial linear multicollinearity (all VIFs < 1.07; Appendix Fig. S3). We additionally checked optimizer convergence and singularity for all 160 mixed-effects models. All models terminated successfully, while two models (1.25%) produced singular fits, indicating negligible estimated variance for the landscape random intercept.

Second, we examined associations between predator and prey community structure. For each predator community metric, we fitted a model containing prey abundance, alpha diversity, beta diversity, and gamma diversity simultaneously as fixed effects. Conversely, each prey community metric was modelled as a function of predator abundance and predator alpha, beta, and gamma diversity.

Before model fitting, we standardized response variables and fixed-effect predictors to a mean of zero and a standard deviation of one within each dispersal scenario. Consequently, model coefficients represent standardized regression coefficients (β), allowing the relative strengths and directions of predictors measured on different scales to be compared. Positive coefficients indicate that an increase in the respective predictor was associated with an increase in the response variable, whereas negative coefficients indicate an inverse relationship.

Following recommendations from White et al. (2014), we do not use p-values to assess statistical model outputs from our simulated data. Instead, for each response variable and dispersal scenario, we extracted standardized β coefficients from the fitted models. We used changes in coefficient magnitude and direction across the 20 dispersal scenarios to evaluate how predator dispersal modified the relative importance of the mean and variance of habitat quality and prey sensitivity, and predator-prey community associations. All mixed-effects models were fitted in R using the lme4 package.

### 2.9 Software

We performed simulations, statistical analyses, and generated figures in R version 4.6.1 (R Core Team, 2021) using the packages deSolve (Soetaert et al., 2010), OCNet (Carraro et al., 2020), vegan (Oksanen et al., 2026), lme4 (Bates et al., 2015), ggplot2 (Wickham, 2016), dplyr, tidyr, and scales. Landscape generation additionally used Python version 3.9.25 with the packages nlmpy (Etherington et al., 2015) and NumPy. Model scripts and analysis code are archived at Zenodo (https://doi.org/10.5281/zenodo.25091964).

## 3 Results and Discussion

Across the simulations, three general patterns emerged (Figs. 4 and 5). First, mean habitat quality and mean prey sensitivity generally had stronger effects on abundance, alpha diversity, and gamma diversity than their corresponding variances. Second, predator dispersal primarily modified the relative strength rather than the overall pattern of these effects: the largest changes generally occurred between no or very little dispersal and established dispersal, while many effects changed more gradually thereafter and the relative ordering of community responses was often maintained. Third, habitat quality variance represented an important exception to the generally stronger effects of mean conditions, showing its strongest effects on beta diversity, particularly at low dispersal. Environmental heterogeneity therefore primarily influenced spatial differentiation among communities rather than consistently increasing local diversity.

**Figure 4.**
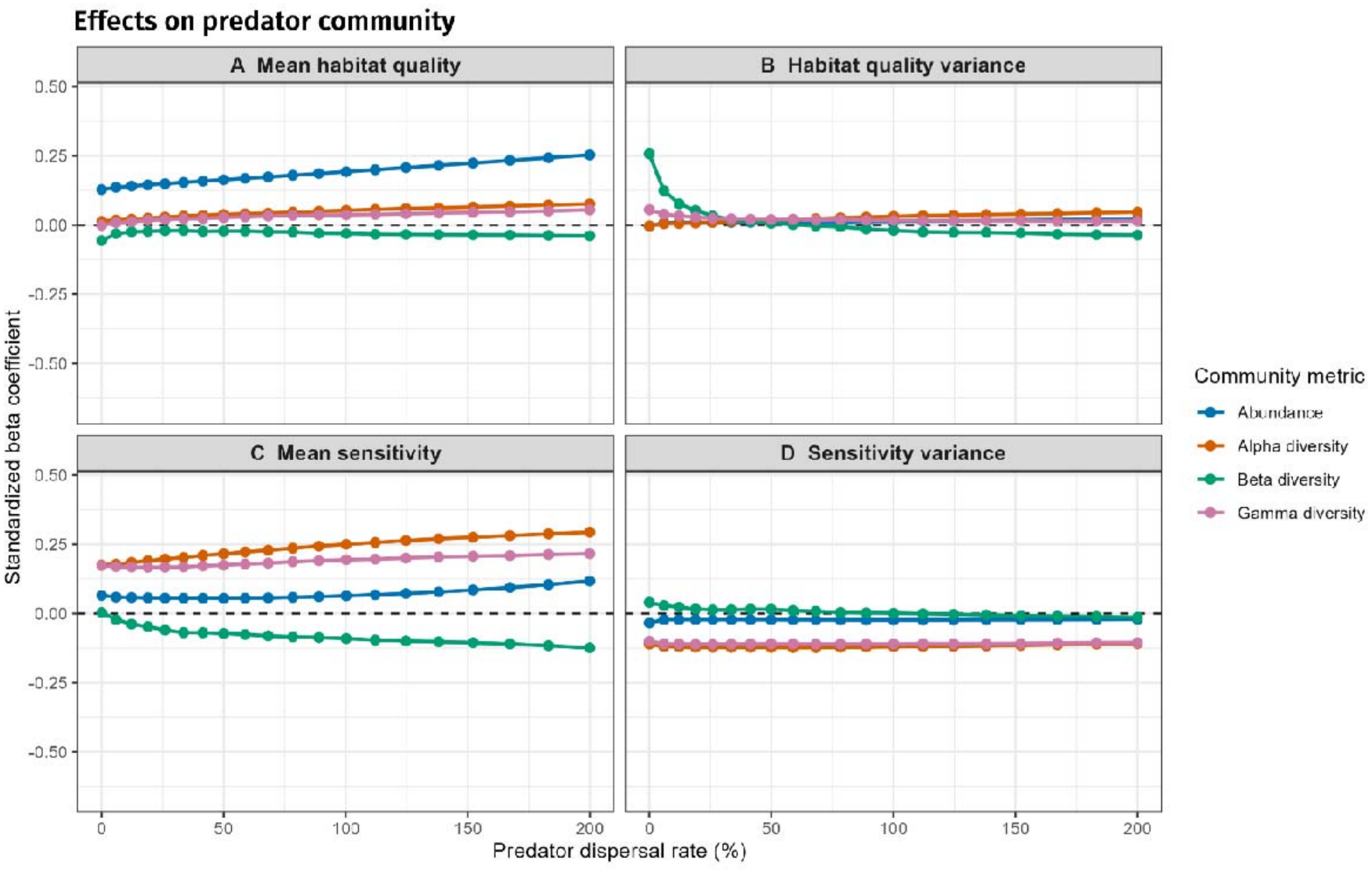
Effects of habitat quality and prey sensitivity on predator community metrics across predator dispersal rates. Standardized regression coefficients (β) from linear mixed-effects models are shown for (A) mean habitat quality, (B) habitat quality variance, (C) mean prey sensitivity, (D) prey-sensitivity variance. Models included all four environmental predictors simultaneously as fixed effects, with landscape identity included as a random intercept. Lines show effects on total predator abundance, mean local (alpha) diversity, beta diversity, and regional (gamma) diversity across increasing predator dispersal rates. Positive and negative coefficients indicate positive and negative associations with the respective community metric, and the dashed horizontal line denotes no effect (β = 0). The y-axis limits are identical to those used for the corresponding prey-community analysis (Fig. 5), allowing direct comparison of effect sizes between trophic levels.

**Figure 5.**
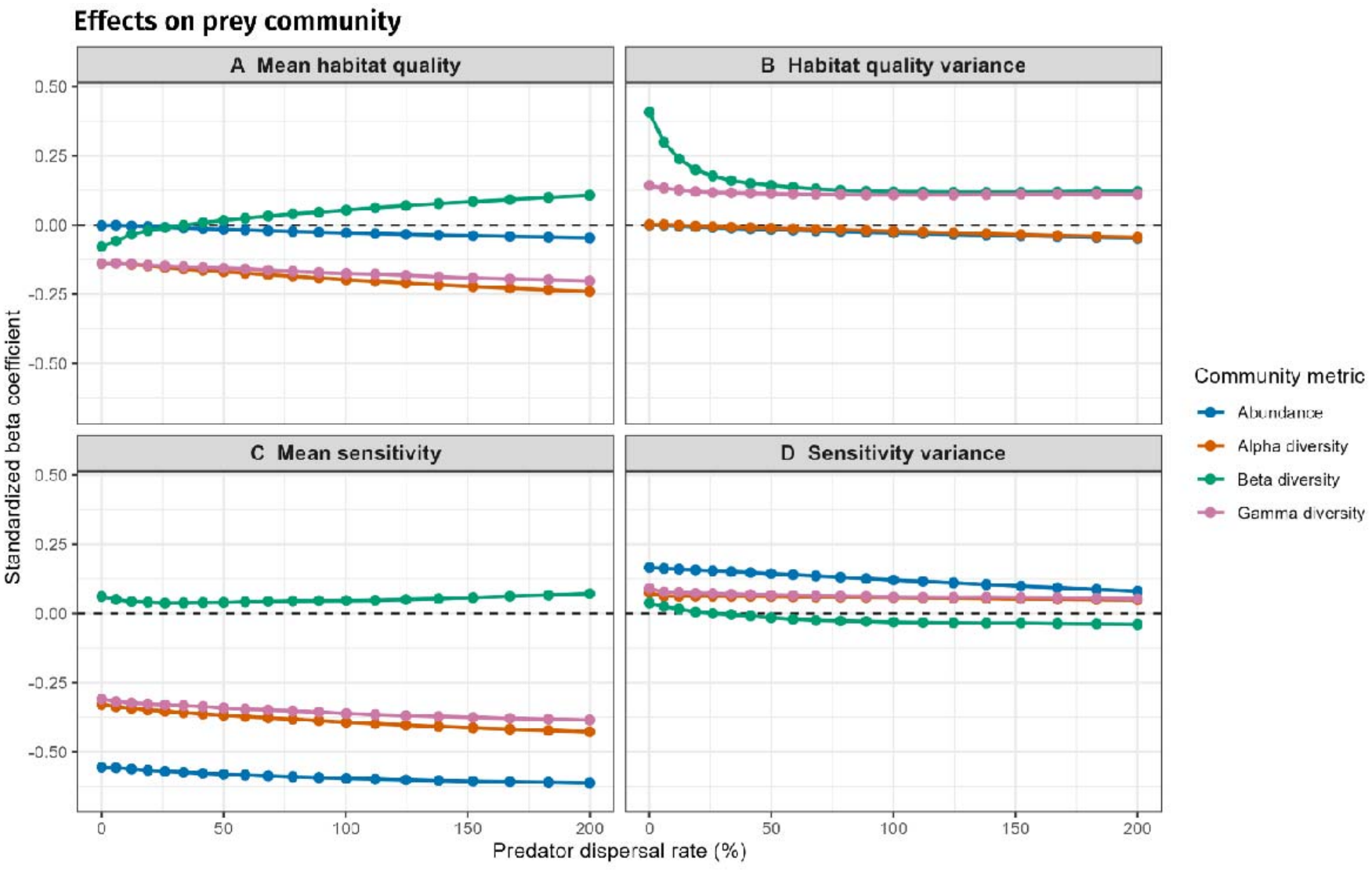
Effects of habitat quality and prey sensitivity on prey community metrics across predator dispersal rates. Standardized regression coefficients (β) from linear mixed-effects models are shown for (A) mean habitat quality, (B) habitat quality variance, (C) mean prey sensitivity, and (D) prey-sensitivity variance. Models included all four environmental predictors simultaneously as fixed effects, with landscape identity included as a random intercept. Lines show effects on total prey abundance, mean local (alpha) diversity, beta diversity, and regional (gamma) diversity across increasing predator dispersal rates. Positive and negative coefficients indicate positive and negative associations with the respective community metric, and the dashed horizontal line denotes no effect (β = 0). The y-axis limits are identical to those used for the corresponding predator-community analysis (Fig. 4), allowing direct comparison of effect sizes between trophic levels.

### Mean conditions dominate overall responses, but prey sensitivity has contrasting trophic effects

Mean habitat quality and mean prey sensitivity had their strongest effects on abundance, alpha diversity, and gamma diversity (Figs. 4 and 5). This result is notable because ecological theory has often emphasized environmental heterogeneity and variation in species responses as mechanisms promoting coexistence, complementarity, and resilience (Mori et al., 2013; Polazzo et al., 2024). Our results do not contradict the importance of such variation, but show that variation around the mean can have considerably weaker effects on community structure than the mean itself. In other words, knowing how heterogeneous a landscape or species pool is may provide limited information without also knowing its average habitat quality or average sensitivity. Habitat quality variance was an important exception, however, because it strongly affected beta diversity at low dispersal. Thus, mean conditions and variation influenced different aspects of community structure: mean conditions primarily affected overall abundance and local or regional richness, whereas environmental variation was particularly important for spatial differentiation among communities.

This distinction is consistent with recent work showing that variation in species responses does not necessarily dominate community-level outcomes. Kunze et al. (2026), for example, found that community stability following pulse disturbances was consistently related to the mean species response, whereas the contribution of response diversity depended strongly on interspecific interactions. Similarly, Jarillo et al. (2026) identified mean taxon tolerance as an important predictor of food-web resistance to environmental change. Although these studies examined stability or resistance rather than late-stage community structure, they reinforce the importance of average species responses for understanding community-level outcomes.

The direction of this strong mean sensitivity effect differed markedly between trophic levels. Increasing mean sensitivity strongly reduced prey abundance, alpha diversity, and gamma diversity, but was associated with increases in several predator metrics, including predator abundance, alpha and gamma diversity. This contrast reflects the dual role of prey sensitivity in our model. Greater sensitivity reduced prey carrying capacity under degraded habitat conditions, but simultaneously increased the ecological efficiency with which consumed prey contributed to predator growth through the assumed positive relationship between prey sensitivity and nutritional quality (Methods section 2.4). Increasing mean sensitivity therefore produced two simultaneous community-wide changes: prey became more strongly constrained by habitat degradation while providing, on average, a greater energetic return to predators.

The resulting predator response may therefore depend not only on prey abundance but also on prey gamma diversity. Prey gamma diversity was positively associated with predator alpha and gamma diversity, whereas total prey abundance showed negative associations with these predator diversity metrics (Appendix Fig. S5). Because the prey metrics were included simultaneously, these relationships should be interpreted as conditional associations rather than evidence for a direct causal effect of prey diversity (or vice versa). Nevertheless, they indicate that the identity and diversity of available prey may be at least as relevant to predator communities as total resource abundance. This interpretation is consistent with an increasingly multitrophic view of biodiversity effects. Barnes et al. (2026), analysing 318 natural food webs across marine, freshwater, and terrestrial ecosystems, found that biodiversity effects on ecosystem functioning depended strongly on food-web complexity, particularly vertical diversity and trophic complementarity, and that predator trophic complementarity enhanced predation fluxes in freshwater food webs. Although their study addressed ecosystem functioning rather than predator diversity, both results emphasize that trophic consequences depend on the composition and structure of interacting communities rather than simply on the quantity of organisms present.

### Dispersal modifies effect strength most strongly at low dispersal

Predator dispersal altered the magnitude of many environmental effects, but the strongest changes generally occurred only until a threshold of dispersal was crossed (Figs. 4 and 5). This suggests that the presence or absence of predator dispersal was often more important than differences in dispersal intensity once a certain limit of connectivity was established. At the same time, dispersal often changed the absolute magnitude of effects without fundamentally altering their relative ordering: community metrics showing comparatively strong or weak responses generally retained this position across dispersal scenarios. Thus, for many responses, the transition from weakly connected to connected habitats appeared more consequential than fine-scale differences among moderate to high dispersal rates. This pattern was not universal, however, as some effects continued to strengthen or weaken across the full dispersal gradient.

This dispersal dependence was particularly pronounced for the effect of habitat quality variance on beta diversity. At low predator dispersal, increasing habitat quality variance strongly increased beta diversity of both prey and predators (green dots), but this positive effect declined rapidly as dispersal increased. Stronger spatial coupling therefore progressively eroded the compositional differences generated by environmental heterogeneity. This agrees with classical metacommunity theory: Mouquet & Loreau (2003) predicted declining beta and gamma diversity with increasing dispersal as local communities become homogenized, while the species-sorting framework similarly predicts that strong dispersal can weaken the correspondence between local environmental conditions and community composition (Leibold et al., 2004). More recent simulations of multitrophic metacommunities have shown that beta diversity declines with increasing dispersal, although the strength of this decline depends on environmental heterogeneity, species adaptation, and dispersal mode (Moisset de Espanés et al., 2026). Our results complement these findings by showing that increasing predator dispersal weakened the effect of habitat-quality variance on beta diversity at both trophic levels.

The response of prey communities is particularly notable because prey populations were restricted to their local habitats in our model. This suggests that predator movement indirectly altered how strongly environmental heterogeneity structured prey communities by redistributing trophic interactions across the landscape. Comparable cross-trophic effects have been demonstrated experimentally. Limberger & Wickham (2011) showed that the effect of connectivity on prey diversity depended strongly on whether predators were able to disperse, with predator movement substantially altering both local and regional prey richness. Similarly, Verreydt et al. (2012) found that dispersal effects propagated through trophic interactions among plankton communities, producing spatial responses in groups whose patterns were not determined by their own dispersal alone. Together, these findings support the idea that dispersal at one trophic level can reorganize community structure at another.

### Environmental heterogeneity primarily increases spatial differentiation

Beyond its dependence on dispersal, habitat quality variance showed a clear pattern across different dimensions of community structure (Figs. 4B and 5B). Its strongest effect was on beta diversity (green dots), whereas effects on local alpha diversity were weak or close to zero (orange) and positive effects on gamma diversity (purple) were generally smaller. Environmental heterogeneity therefore did not primarily increase the number of species coexisting within individual habitats, but instead increased differences in community composition among habitats. This pattern is consistent with the species-sorting perspective of metacommunity theory, in which environmental differences generate compositional differentiation when species vary in their environmental responses (Leibold et al., 2004) . More broadly, Rolls et al. (2023) identified spatial environmental variability as an important driver of beta-diversity change, while da Silva et al. (2026) found that environmental factors explained a substantial share of community dissimilarity in freshwater metacommunities, particularly through species replacement.

The weak response of alpha diversity in our simulations contrasts with the global freshwater synthesis of Agra et al. (2024), which found a generally positive relationship between environmental heterogeneity and local diversity. One possible explanation is that environmental heterogeneity in our model represents variation across different habitats, rather than multidimensional variation within each habitat. Under this model structure, heterogeneity primarily changes which species persist in different habitats rather than increasing the number of niches available within each habitat. However, direct comparison is limited because Agra et al. (2024) considered a broader range of environmental variables and spatial scales, whereas our model represented environmental heterogeneity as variation in a single habitat quality gradient among habitats. These differences in how environmental heterogeneity was represented may partly explain the contrasting effects on alpha diversity.

### Limitations and model assumptions

Several assumptions of our modelling framework should be considered when interpreting these results. First, habitat degradation was represented by a single habitat quality gradient, whereas natural freshwater ecosystems are exposed to multiple, interacting environmental stressors whose effects may be additive, antagonistic, or synergistic (Orr et al., 2024). In addition, prey sensitivity to habitat quality was positively coupled to the ecological efficiency with which prey supported predator growth. This relationship was motivated by evidence that aquatic insects can provide particularly high-quality nutritional subsidies to terrestrial predators (Ohler et al., 2023; Parmar et al., 2022; Twining et al., 2019), but it effectively links two traits that may vary independently in natural communities. Consequently, the strong and contrasting effects of mean prey sensitivity on prey and predator communities partly reflect this imposed relationship. Future models could vary environmental sensitivity and energetic value independently, or explicitly manipulate the strength of their covariance.

Second, dispersal was restricted to predators, allowing us to isolate consumer-mediated spatial effects on otherwise non-dispersing prey communities. In natural metacommunities, however, organisms at several trophic levels disperse, and differences in movement among trophic groups can substantially modify the spatial scale of species interactions (Guzman et al., 2019) . Allowing prey dispersal could therefore alter both the degree of community homogenization and the strength of predator-prey spatial coupling observed here. Furthermore, prey species did not compete for resources. Competition and predation can interact to determine species coexistence (Chesson & Kuang, 2008), and incorporating competition could consequently modify local and regional diversity responses, particularly where prey species respond similarly to habitat conditions.

Finally, predator movement was represented using landscape-derived dispersal matrices that were subsequently scaled across dispersal scenarios. This approach allowed us to manipulate overall dispersal intensity while retaining landscape-specific connectivity, but it necessarily simplifies the processes governing movement among habitats. Assumptions and limitations of this dispersal framework, including its sensitivity to movement parameters, are described in detail in Elsässer et al. (2026).

### Implications for real world meta communities

Our results suggest that maintaining high habitat quality across the broader landscape may be more important than preserving variation among habitats. Because mean habitat quality generally had stronger effects on several community properties than habitat quality variance, improving conditions across many habitats may provide greater benefits than concentrating high habitat quality in only a small subset of sites, although our model did not explicitly compare alternative conservation strategies. At the same time, environmental heterogeneity remained particularly important for beta diversity, especially at low dispersal, indicating that landscape-wide improvements should not come at the expense of natural differences among habitats. Maintaining a mosaic of suitable but environmentally distinct habitats may therefore help preserve regional compositional diversity (Rolls et al., 2023; Socolar et al., 2016) .

Our dispersal results further suggest that the transition from little or no movement among habitats to established dispersal may be particularly consequential, whereas additional increases at moderate to high dispersal often produced more gradual changes in environmental effects. This highlights that dispersal can modify how strongly environmental conditions are expressed in community structure, without necessarily changing which community properties respond most strongly. At the same time, greater movement is not universally beneficial for all components of biodiversity: while dispersal can facilitate colonization and persistence, strong spatial coupling may also homogenize local communities and reduce spatial differentiation (Cadotte, 2006; Grainger & Gilbert, 2016).

Finally, our results suggest that changes in prey abundance alone may provide an incomplete picture of consequences for higher trophic levels. Predator responses also depended on prey community structure and, through the assumed relationship between prey sensitivity and ecological efficiency, on the energetic value of different prey species. In aquatic-terrestrial food webs, where emergent aquatic insects can differ substantially in their nutritional value to terrestrial consumers (Ohler et al., 2023; Twining et al., 2019), this highlights the potential importance of considering changes in prey identity and composition alongside changes in total prey abundance.

## Conclusion

Our simulations show that mean environmental conditions, environmental heterogeneity, species responses, and dispersal shape different dimensions of multitrophic metacommunities rather than acting as equivalent drivers of biodiversity. Mean habitat quality and mean prey sensitivity generally had stronger effects on abundance, alpha diversity, and gamma diversity than their corresponding variances, indicating that the average state of the environment and species pool can be more important for overall community structure than variation around those means. Habitat quality variance represented an important exception: its strongest effects were on beta diversity, particularly at low dispersal, showing that environmental heterogeneity primarily generated differences in community composition among habitats rather than consistently increasing local diversity.

Predator dispersal mainly modified the strength of these relationships rather than fundamentally changing which community properties responded most strongly. The largest changes generally occurred between no or very little dispersal and scenarios in which dispersal was established, whereas many effects changed more gradually thereafter. For habitat-quality variance and beta diversity, however, increasing predator dispersal strongly weakened the effect of environmental heterogeneity at both trophic levels. This response was particularly notable for prey, which did not disperse among habitats, demonstrating that movement at one trophic level can indirectly alter community structure at another. More broadly, our results suggest that the consequences of environmental change depend not only on average conditions or environmental heterogeneity alone, but also on how species differ in their responses and how trophic interactions and dispersal connect local communities.

## Acknowledgements

This research was funded by the Deutsche Forschungsgemeinschaft (DFG, German Research Foundation) – Project No. 326210499 (GRK 2360).

## Notes

### Competing Interest Statement

The authors have declared no competing interest.

