## Appendix for "Mean versus variance: The effects of habitat quality and prey sensitivity on multitrophic metacommunities"

**Table S1. Baseline parameter values and sampling distributions used in the predator–prey metacommunity model.** Baseline values were adapted from Elsässer et al. (2026) , except where modifications are described in Section 2.4. Parameter values were sampled from uniform distributions for each community parameterization, with predator mortality and ecological efficiency jointly determined by a shared scaling factor. Predator dispersal was additionally adjusted according to the 20 dispersal scenarios listed in Table S2.

| **Parameter** | Symbol | Baseline value | Values used in simulation |
| --- | --- | --- | --- |
| Prey intrinsic growth rate | $\mu_{i}$ | 0.5 | $Uniform(0.25,0.75)$ |
| Prey carrying capacity | $k_{i}$ | 4000 | $Uniform(2000,6000)$ |
| Predator attack rate | $a_{ij}$ | 0.00666 | $Uniform(0,0.00999)$ |
| Predator handling time | $h_{ij}$ | 0.0192 | $Uniform(0.0096, 0.0288)$ |
| Predator mortality rate | $m_{j}$ | 0.11 | $0.11c_{j}$ |
| Predator ecological efficiency | $e_{j}$ | 0.025 | $0.025c_{j}$ |
| Predator life-history scaling factor | $c_{j}$ | 1 | $Uniform(0.5,1.5)$ |
| Prey sensitivity to habitat quality | $s_{i}$ | - | $Uniform(0,1)$ |
| Predator dispersal coefficient | $p_{j}$ | - | $0.0833*v*Uniform(0.5,1.5)$ |
| Dispersal scenario multiplier | $v$ | - | 20 values ranging from 0 to 2 |

**Derived habitat quality and parameter relationships**

$$q_{x}=1-0.75 \frac{A_{agri}}{A_{tot}-A_{stream}}$$

$$q_{i,x}=1-s_{i}+s_{i}q_{x}$$

$$\varepsilon_{ij}=e_{j}s_{i}$$

$$m_{j}=0.11c_{j}, e_{j}=0.025c_{j}$$

Here, $A_{agri}$, $A_{stream}$, and $A_{tot}$ represent agricultural, stream, and total landscape area, respectively. Landscape derived habitat quality $q_{x}$ was used to calculate the effective habitat quality $q_{i,x}$ experienced by prey species $i$, depending on its sensitivity $s_{i}$. Prey sensitivity also modified the ecological efficiency $\varepsilon_{ij}$ with which consumed prey contributed to predator growth. The shared predator-specific scaling factor $c_{j}$ introduced a positive relationship between predator mortality $m_{j}$ and baseline ecological efficiency $e_{j}$.

**Table S2. Reference predator dispersal levels used across the 20 simulation scenarios.** Dispersal levels are expressed as percentages of the reference dispersal intensity used in Elsässer et al. (2026) , with 0% representing no dispersal and 200% representing twice the reference intensity. Scenarios were spaced nonlinearly, with smaller intervals at low dispersal levels to capture changes in community responses at low dispersal. Within each scenario, predator-specific dispersal proportions were randomly sampled from a uniform distribution ranging from 50% to 150% of the respective scenario reference level.

| **Scenario** | **Reference dispersal level (%)** |
| --- | --- |
| 1 | 0.00 |
| 2 | 5.95 |
| 3 | 12.26 |
| 4 | 18.94 |
| 5 | 26.02 |
| 6 | 33.52 |
| 7 | 41.47 |
| 8 | 49.89 |
| 9 | 58.82 |
| 10 | 68.27 |
| 11 | 78.29 |
| 12 | 88.90 |
| 13 | 100.14 |
| 14 | 112.06 |
| 15 | 124.68 |
| 16 | 138.05 |
| 17 | 152.22 |
| 18 | 167.24 |
| 19 | 183.15 |
| 20 | 200 |

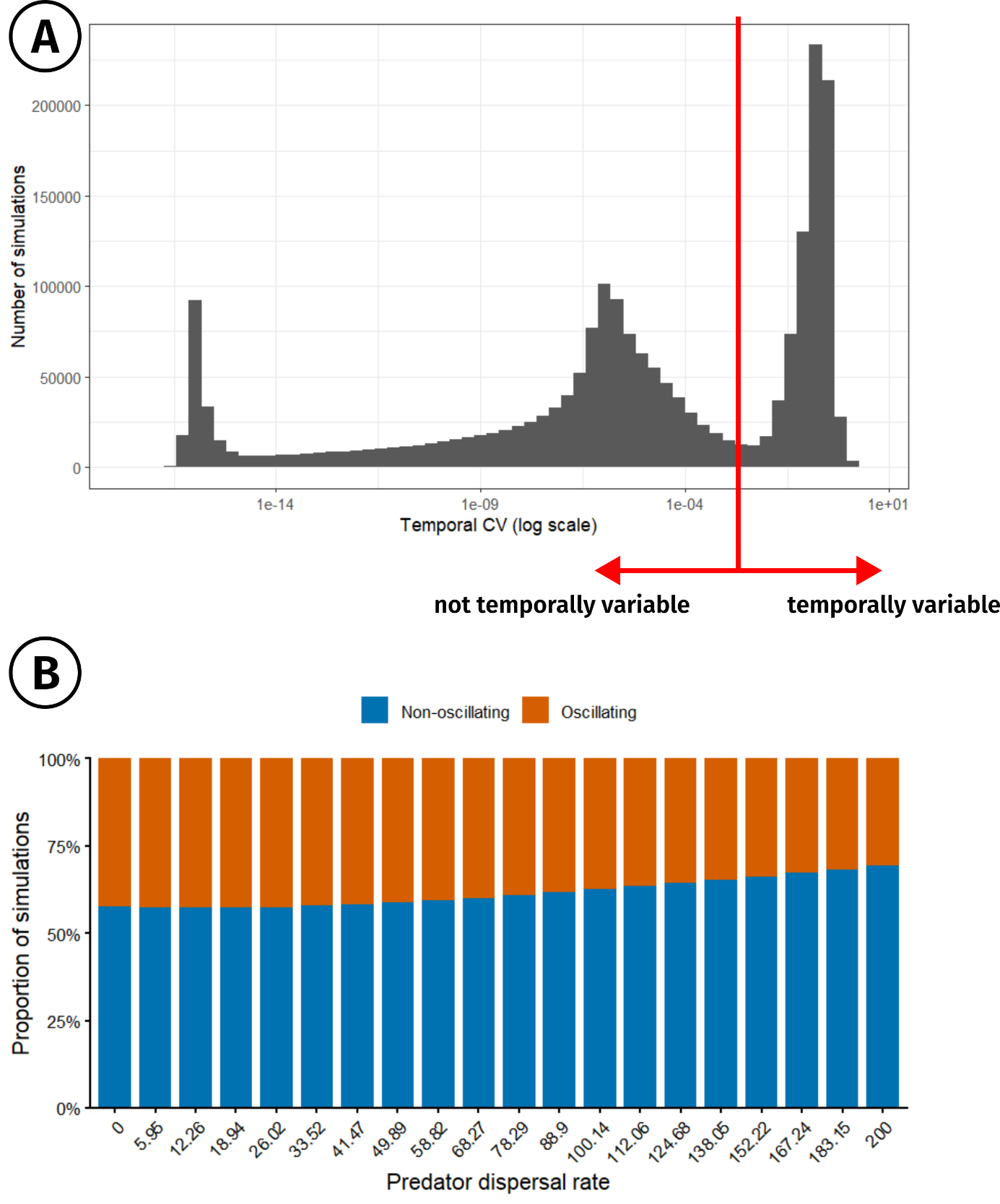

**Figure S1. Temporal variability and classification of simulated predator-prey metacommunities.** (A) Distribution of system-level temporal coefficients of variation (CV) across all simulations, shown on a logarithmic scale. The red vertical line indicates the threshold of CV = 10⁻³ used to distinguish temporally stable from temporally variable communities. This threshold was selected based on inspection of the CV distribution and representative simulation trajectories (Fig. 3), separating communities with approximately constant late-stage abundances from those showing persistent temporal variability, commonly in the form of predator–prey oscillations. (B) Proportion of simulations classified as non-oscillating (blue) or oscillating (orange) across the 20 predator dispersal scenarios. Overall, 61.5% of simulations were classified as temporally stable and 38.5% as temporally variable. Because abundances at a single endpoint could depend strongly on the phase of these fluctuations, all subsequent abundance and diversity metrics were calculated using mean species abundances over the final 2,000 simulated days (t = 8000–10,000).

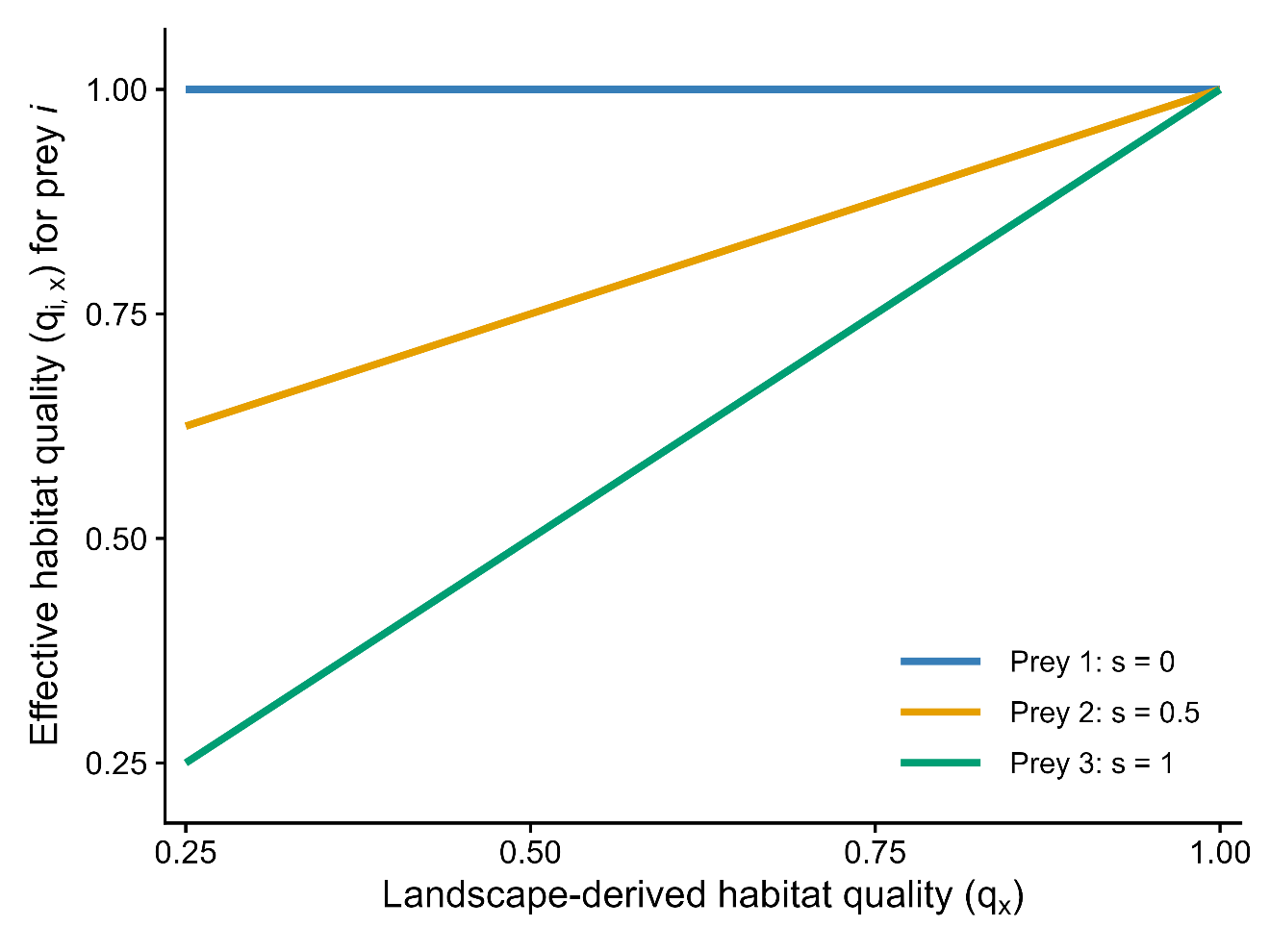

**Figure S2. Relationship between landscape-derived habitat quality and effective habitat quality for prey species with different sensitivities.** Effective habitat quality $q_{i,x}$ was calculated as $q_{i,x}=1-s_{i}+s_{i}q_{x}$ , where $q_{x}$ represents the landscape derived habitat quality of habitat $x$ and $s_{i}$ denotes the sensitivity of prey species $i$ to habitat quality. Three hypothetical prey species illustrate this relationship, representing no sensitivity ($s_{i}=0$, blue), intermediate sensitivity ($s_{i}=0.5$, orange), and maximum sensitivity ($s_{i}=1$, green). Insensitive prey species experience constant effective habitat quality regardless of environmental conditions, whereas fully sensitive species experience the landscape derived habitat quality directly. Consequently, differences in effective habitat quality among habitats increase with prey sensitivity.

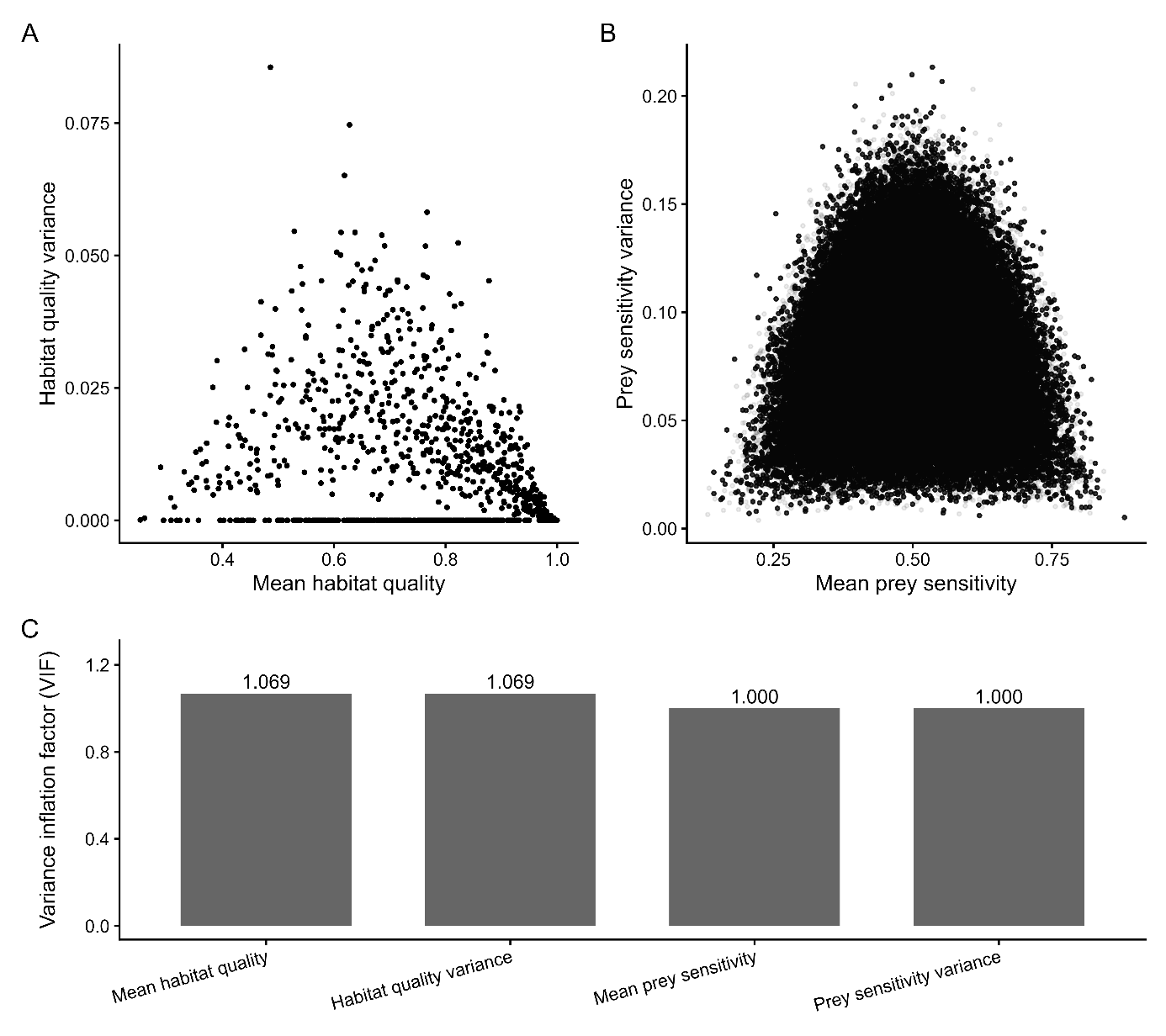

**Figure S3. Relationships between predictor means and variances and assessment of multicollinearity.** (A) Relationship between mean habitat quality and habitat quality variance across simulated landscapes. (B) Relationship between mean prey sensitivity and prey sensitivity variance across simulated community parameterizations. (C) Variance inflation factors (VIFs) for the four environmental predictors included simultaneously in the linear mixed-effects models: mean habitat quality, habitat quality variance, mean prey sensitivity, and prey sensitivity variance. VIFs were 1.069 for both habitat quality predictors and approximately 1.000 for both prey sensitivity predictors, indicating negligible linear multicollinearity among the predictors.

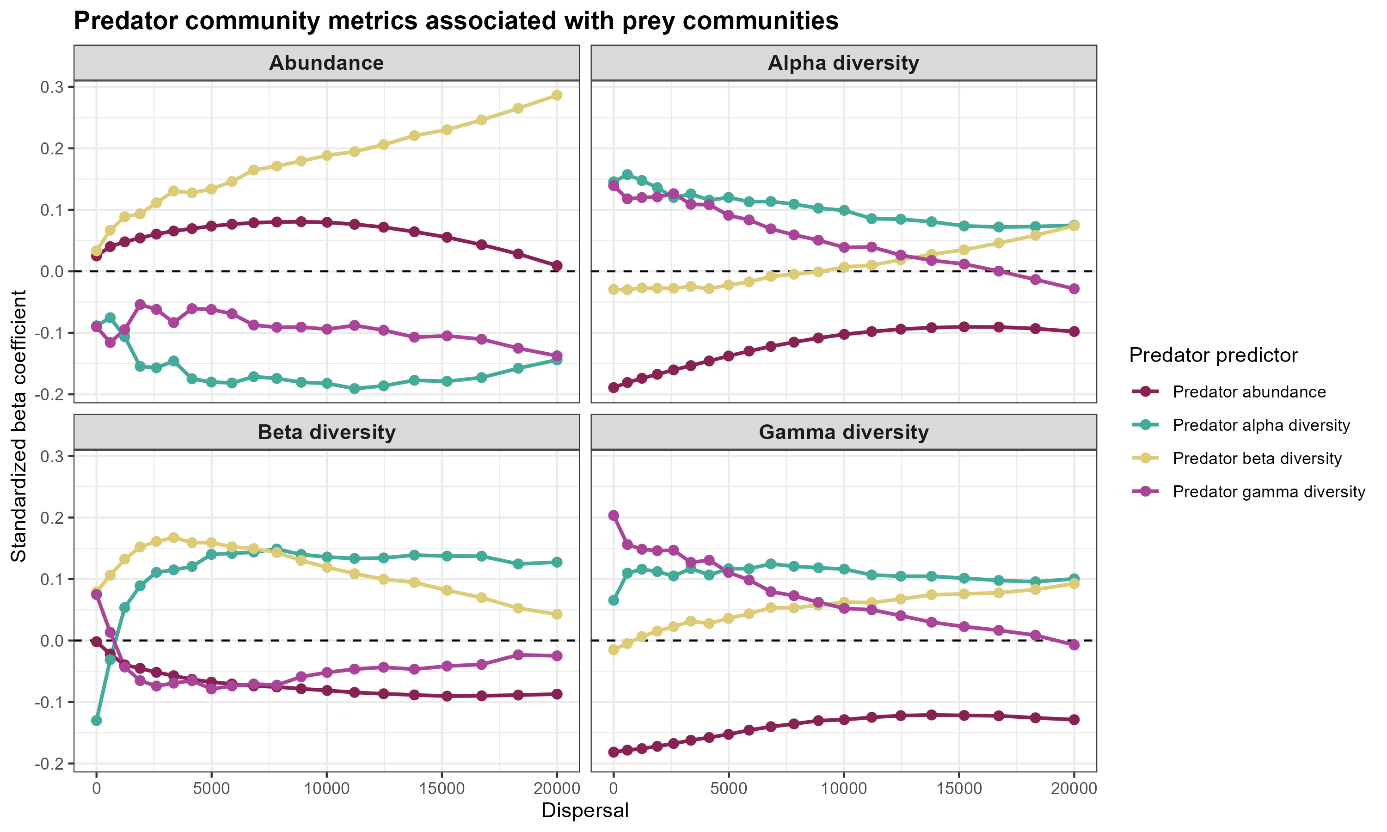

**Figure S4. Associations between predator community metrics and prey community structure across predator dispersal rates.** Standardized regression coefficients (β) from linear mixed-effects models predicting (A) total prey abundance, (B) prey alpha diversity, (C) prey beta diversity, and (D) prey gamma diversity. Models included predator abundance, alpha diversity, beta diversity, and gamma diversity simultaneously as fixed effects, with landscape identity included as a random intercept. Colored lines represent the associations between each predator community metric and the respective prey response variable across 20 predator dispersal scenarios. Positive and negative coefficients indicate positive and negative conditional associations, respectively, while the dashed horizontal line denotes no association (β = 0).

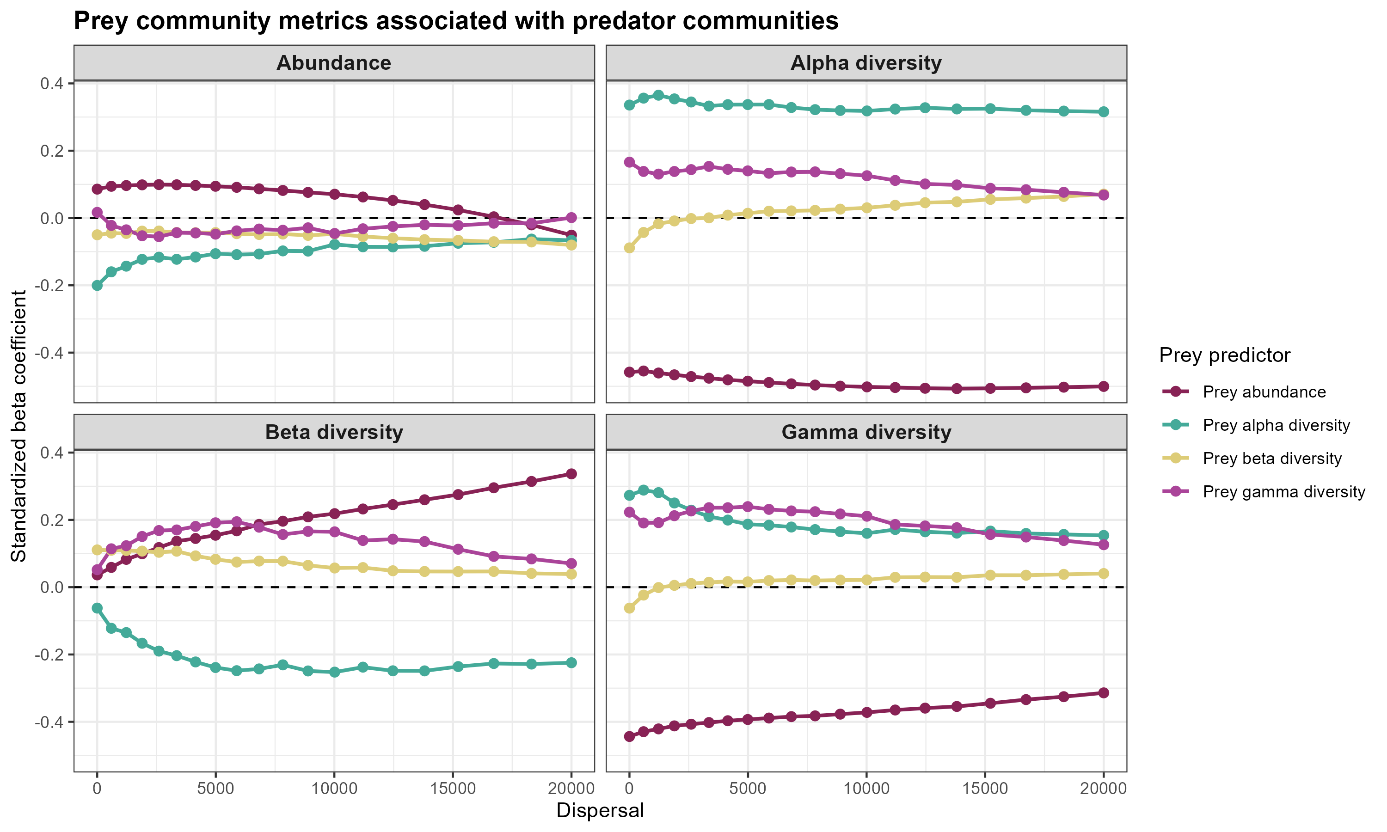

**Figure S5. Associations between prey community metrics and predator community structure across predator dispersal rates.** Standardized regression coefficients (β) from linear mixed-effects models predicting (A) total predator abundance, (B) predator alpha diversity, (C) predator beta diversity, and (D) predator gamma diversity. Models included prey abundance, alpha diversity, beta diversity, and gamma diversity simultaneously as fixed effects, with landscape identity included as a random intercept. Colored lines represent the associations between each prey community metric and the respective predator response variable across 20 predator dispersal scenarios. Positive and negative coefficients indicate positive and negative conditional associations, respectively, while the dashed horizontal line denotes no association (β = 0).

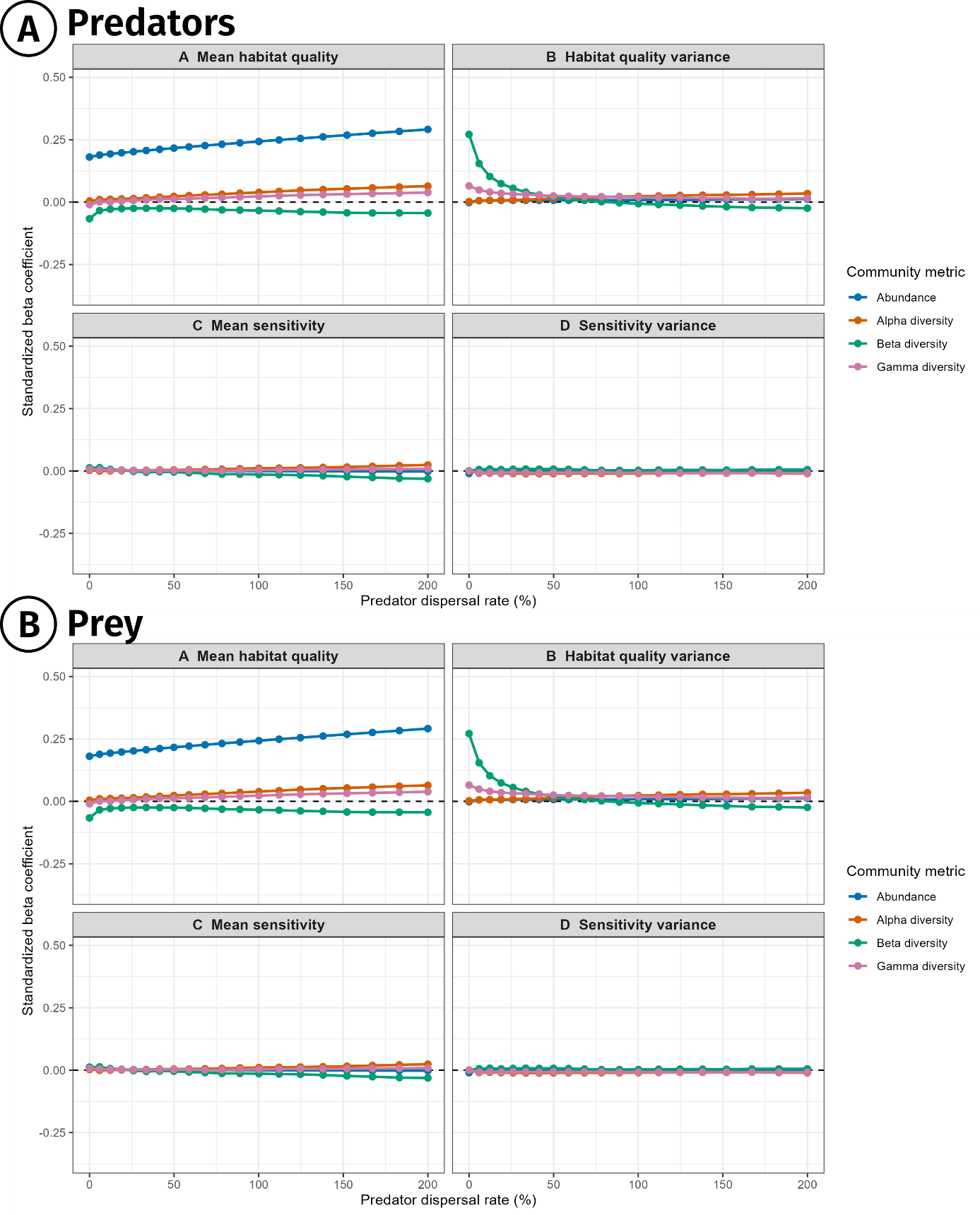

**Figure S6. Sensitivity analysis of the effects of habitat quality and prey sensitivity on community metrics using a restricted prey sensitivity range of 0.5–1.** Standardized regression coefficients (β) from linear mixed-effects models are shown for predator communities (A – upper panels) and prey communities (B - lower panels) across 20 predator dispersal scenarios. Prey sensitivity values were sampled from a uniform distribution between 0.5 and 1, rather than the range of 0–1 used in the main simulations. Panels show the effects of (A) mean habitat quality, (B) habitat quality variance, (C) mean prey sensitivity, and (D) prey sensitivity variance. Models included all four predictors simultaneously as fixed effects, with landscape identity as a random intercept. Colored lines represent effects on total abundance, alpha diversity, beta diversity, and gamma diversity. The dashed horizontal line indicates no effect (β = 0).

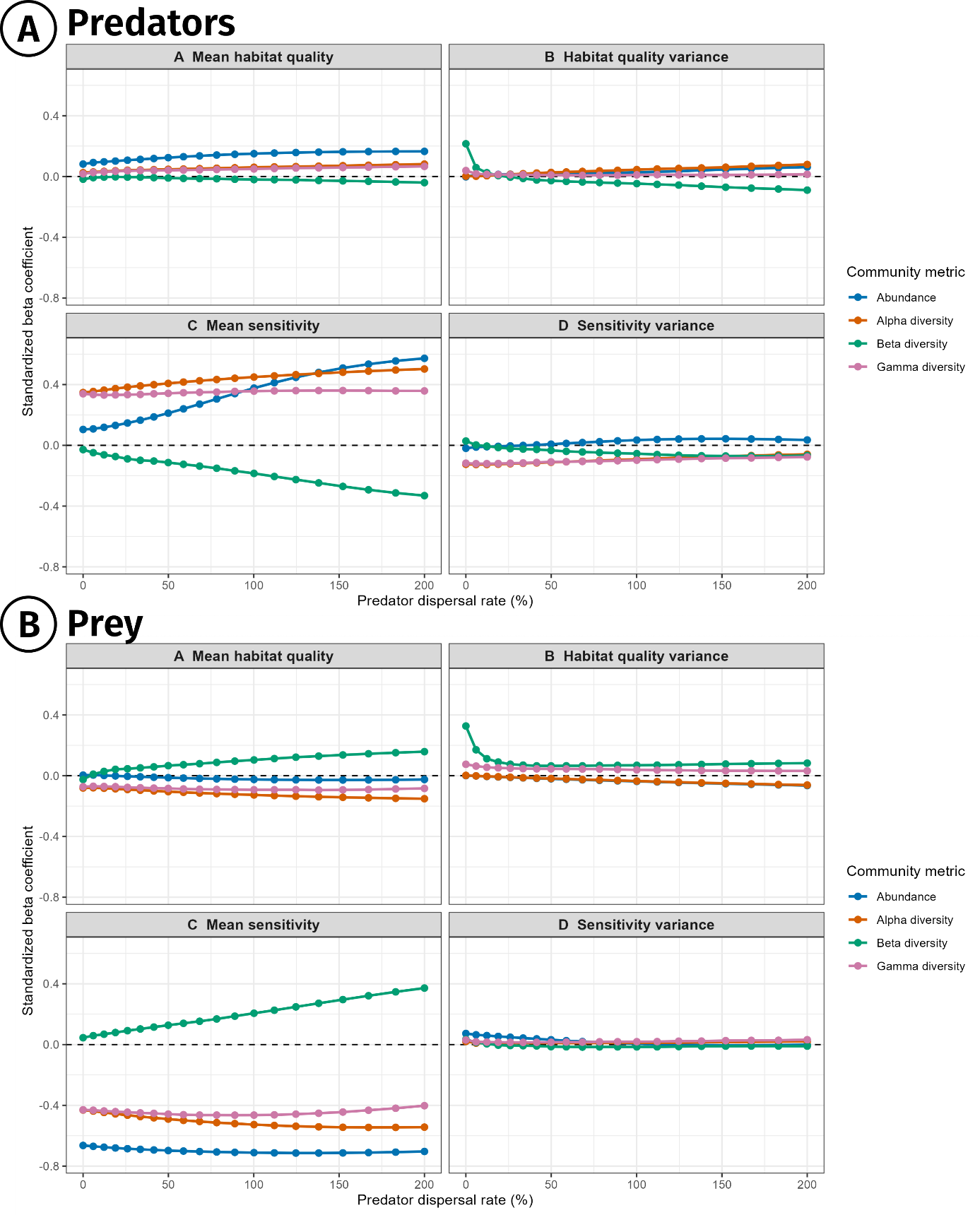

**Figure S7. Sensitivity analysis of the effects of habitat quality and prey sensitivity on community metrics using a restricted prey sensitivity range of 0–0.5.** Standardized regression coefficients (β) from linear mixed-effects models are shown for predator communities (A – upper panels) and prey communities (B – lower panels) across 20 predator dispersal scenarios. Prey sensitivity values were sampled from a uniform distribution between 0 and 0.5, rather than the range of 0–1 used in the main simulations. Panels show the effects of (A) mean habitat quality, (B) habitat quality variance, (C) mean prey sensitivity, and (D) prey sensitivity variance. Models included all four predictors simultaneously as fixed effects, with landscape identity as a random intercept. Colored lines represent effects on total abundance, alpha diversity, beta diversity, and gamma diversity. The dashed horizontal line indicates no effect (β = 0).

Elsässer, T., Leroux, S. J., Schäfer, R. B., & Spaak, J. W. (2026). How dispersal and habitat quality shape aquatic–terrestrial metacommunities. *Ecosphere*, *17*(6), e70646. https://doi.org/10.1002/ecs2.70646
